# Tousled-like kinase 2 mediates RNaseH1 phosphorylation to maintain R-loop homeostasis

**DOI:** 10.64898/2026.12.04.771495

**Authors:** Victor M. Corral, Wannasiri Chiraphapphaiboon, Niraja A. Soman, Ya-Chu Chang, Kali M. McDonough, Maxwell Bannister, Shayla R. Fish, Hannah E. Terry, Sayantani Sinha, Nuri A. Temiz, Stanley C. Lee, Hai Dang Nguyen

## Abstract

R-loops, three-stranded nucleic acid structures containing an RNA:DNA hybrid and a displaced single-stranded DNA, have emerged as a source of genomic instability. Here, we identify Tousled-like kinase 2 (TLK2) as a previously unrecognized regulator of R-loop homeostasis. We demonstrate that TLK2 interacts with and promotes phosphorylation of RNaseH1 at serine 76 (S76). Notably, this modification occurs independently of the canonical DNA damage response kinases ATM and ATR, revealing a distinct phosphorylation-driven mechanism in R-loop regulation. Moreover, TLK2-mediated phosphorylation of RNaseH1 is contingent upon RNaseH1’s ability to bind to R-loops, suggesting a feedforward mechanism that enhances R-loop resolution. Functionally, the phosphorylation-defective RNaseH1-S76A mutant reduced association with R-loops and impaired interaction with RPA, resulting in persistent R-loop accumulation and increased genomic instability. Together, these findings establish TLK2 as a critical modulator of RNaseH1 function and highlight its role in safeguarding genome integrity through R-loop regulation.

## INTRODUCTION

Genomic instability arises from a variety of cellular processes in the genome, including DNA replication and transcription^1–5^. An R-loop is a three-stranded nucleic acid structure, consisting of an RNA:DNA hybrid (R:D) and a displaced single-stranded (ss) DNA. Although R-loops have physiological functions, they have emerged as a source of genomic instability and have been linked to neurological diseases and cancers^6,7^. Aberrant accumulation and/or distribution of R-loops in the genome impedes approaching replication forks, causes fork stalling, and can initiate subsequent fork collapse, if not properly stabilized. Collapsed replication forks generate DNA double-stranded breaks (DSBs), a hallmark of genomic instability^8^. In addition, aberrant R-loops become substrates for different nucleases, increasing the nucleolytic cleavage of DNA at R-loops, which ultimately causes DSBs^9,10^. Accumulating evidence from genome-wide genetic and proteomic studies highlights a large number of RNA processing genes involved in genome maintenance^11–14^. Correspondingly, depleting a subset of RNA processing genes in cells results in increased genomic instability caused by R-loop accumulation^11^. The harmful influence of R-loops on genomic instability underscores the need for tight regulation of R-loops in the genome.

R-loops are tightly regulated by different processes that prevent the RNA from hybridizing to DNA, alleviate RNA polymerase pausing, and physically remove RNA from RNA:DNA hybrids^1,15^. Enzymes in the RNaseH family, RNaseH1 and RNaseH2, are capable of degrading the RNA moiety within RNA:DNA hybrids^16^. Although RNaseH1 overexpression is the “standard” method for resolving R-loops in cells^11^, RNaseH1 regulation in cells is still poorly understood. RNaseH1 consists of an RNA:DNA hybrid binding (HB) domain and a catalytic (CAT) domain connected through a long interconnecting domain^16–18^. While the binding of the CAT domain of RNaseH1 to the 2’-OH groups of four consecutive ribose molecules is sufficient for its activity^19^, the HB domain also interacts with RNA:DNA hybrids and stimulates RNaseH1 activity^17^. In addition, RNaseH1 associates with R-loops through its direct interaction with Replication Protein A (RPA), a ssDNA-binding protein that coats the displaced ssDNA region of an R-loop^20^. RNaseH1:RPA interaction via its HB region is required for RNaseH1’s association on chromatin and stimulatory activity by RPA, which is critical to suppress R-loop-associated genomic instability. How the RNaseH1:RPA complex is regulated for its recruitment to chromatin to prevent R-loop-induced stresses in cells is not known. A previous study revealed that human RNaseH1 displays several isoelectric points using 2D gel electrophoresis, hinting at potential phosphorylated RNaseH1 species^21^. This is consistent with the identification of putative RNaseH1 phospho-peptides in human cells, raising the possibility that RNaseH1 phosphorylation may contribute to its function in cells^22,23^. The poor fundamental understanding of how RNaseH1 regulates R-loop homeostasis highlights a significant knowledge gap regarding how RNaseH1 safeguards cells against genomic instability.

The Tousled-like kinases (TLKs) are an evolutionarily conserved family of serine-threonine kinases that play essential roles in genome and epigenome maintenance including DNA replication and repair, transcription, cell cycle progression, and chromatin assembly^24–26^. The TLK family consists of TLK1 and TLK2, which share 84% amino acid sequence identity^25^. TLK1 and TLK2 can homo– and hetero-dimerize, a process thought to promote their trans-activation^26^. These complexes can further oligomerize, potentially enhancing their activity or enabling additional functions. While TLKs interact with numerous factors across different cellular processes, only a subset of these interactors has been confirmed as substrates of both TLK1 and TLK2, suggesting overlapping TLK1/2 functions in substrate phosphorylation^26–28^. Interestingly, while *TLK1* deletion in mouse models and cell lines is viable, *TLK2* deletion is lethal^29^, pointing to potentially unknown TLK2-specific functions in cells. Clinically, TLK2 copy number amplification is frequently observed in various cancers and is linked to poor prognosis^30,31^, whereas *TLK2* gene mutations have been associated with neurodegenerative disorders^25^. Despite its diverse roles in genome maintenance, the molecular mechanisms by which TLK2 safeguards genome stability remain poorly understood.

In this study, we identify a new role for TLK2 in regulating R-loop homeostasis to promote genomic stability. TLK2 loss leads to increased R-loop levels in cells, resulting in heightened genomic instability in an R-loop-dependent manner. Mechanistically, TLK2 interacts with RNaseH1 at R-loops and facilitates RNaseH1 phosphorylation at Ser76. In turn, RNaseH1^S76^ phosphorylation is critical for retaining RNaseH1 at R-loops and enhancing its interaction with RPA. Finally, TLK2-dependent RNaseH1^S76^ phosphorylation plays a critical role in suppressing R-loops and associated genomic instability.

## RESULTS

### RNaseH1 is phosphorylated in human cells

RNaseH1 was reported to exhibit multiple isoelectric points^21^, suggesting potential phosphorylation status in human cells. To determine the phosphorylation status of RNaseH1, we transfected S protein, Flag, and Streptavidin binding protein (SFB) tagged, nuclear version of RNaseH1 (SFB-RNaseH1^WT^) in HEK293T cells and subjected to immunoprecipitation (IP) and tandem mass spectrometry. We identified four phosphorylation sites on RNaseH1, clustering in two regions, one at the junction between the HB domain and the interconnector loop, and the other within the CAT domain (**Figure 1A**). SFB-RNaseH1^S76A^ mutant diminished phosphorylation at Ser74, Ser76, and Ser80 sites, but not Ser233, suggesting that Ser76 is the major phosphorylation site. Herein, we focused on RNaseH1 phosphorylation at Ser76 for further characterization.

**Figure 1.**
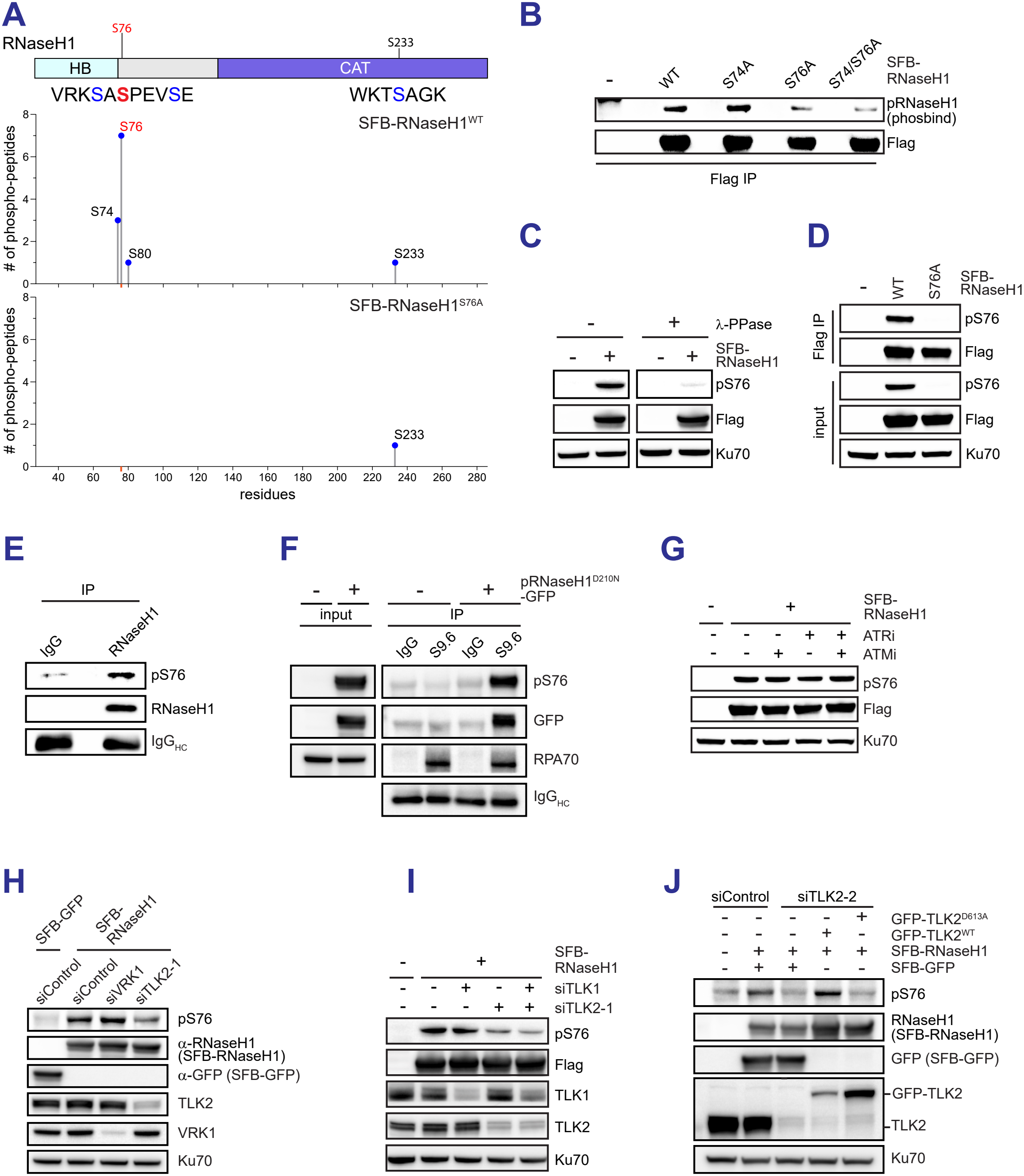
TLK2 mediates RNaseH1-Ser76 phosphorylation. (**A**) Numbers of phospho-peptides detected by mass spectrometry from SFB-RNaseH1^WT^ and SFB-RNaseH1^S76A^ Flag IPs. (**B**) Phosbind reagent detection of indicated SFB-RNaseH1 wildtype and mutants. (**C**) Immunoblot of SFB-RNaseH1-expressing cells using a pS76 phospho-specific antibody. Phosphatase treatment was conducted on the membrane prior to western blot. (**D**) Immunoblot of SFB-RNaseH1^WT^ and SFB-RNaseH1^S76A^ in whole cell extracts and Flag IPs. (**E**) pS76 immunoblot of endogenous RNaseH1. (**F**). Immunoblot of indicated proteins in IgG and S9.6 IPs of untransfected or RNaseH1^D210N^-GFP expressing cells. (**G**) SFB-RNaseH1-expressing HEK293T cells were treated with ATMi (10µM) or ATRi (10µM) or both for 1h. Immunoblot of cell lysates using indicated antibodies. (**H**) HEK293T cells were transfected with either SFB-GFP or SFB-RNaseH1 followed by transfection of indicated siRNAs for 48h. Western blot was performed using indicated antibodies. (**I**) SFB-RNaseH1-expressing HEK293T cells were transfected with indicated siRNAs for 48h and subjected to immunoblotting. (**J**) HEK293T cells were transfected with indicated cDNAs, followed by siRNA transfection for 48h. Immunoblot was performed using indicated antibodies.

To validate our mass spectrometry results, SFB-RNaseH1^WT^ IP was paired with Phosbind reagent to detect RNaseH1 phosphorylation status. A strong band was detected by Phosbind in SFB-RNaseH1^WT^ IP, but not in untransfected control IP (**Supplementary Figure 1A**). RNaseH1^S76A^ and RNaseH1^S74/76A^, but not RNaseH1^S74A^ IPs showed reduced RNaseH1 phosphorylation, confirming that RNaseH1 is phosphorylated mainly at Ser76 (**Figure 1B**). The residual Phosbind signal in RNaseH1^S74/76A^ mutant may indicate phosphorylated RNaseH1 at Ser233.

We generated a phospho-specific antibody against phosphorylated RNaseH1^S76^ (pS76). To test pS76 antibody specificity, we treated membranes with or without lambda phosphatase (λ-PPase) prior to immunoblot. The λ-PPase-treated membrane diminished camptothecin (CPT)-induced RPA32 phosphorylation (RPA32 pS33, **Supplemental Figure S1B**). Similarly, the λ-PPase-treated membrane, but not the untreated membrane, showed reduced pS76 levels (**Figure 1C**). The anti-pS76 recognized SFB-RNaseH1^WT^, but not SFB-RNaseH1^S76A^ or SFB-RNaseH1^S74/76A^ mutants in both whole cell extracts and IP samples (**Figure 1D, Supplemental Figure S1C**). Importantly, anti-pS76 also detected endogenous RNaseH1, providing evidence that RNaseH1^S76^ phosphorylation occurs in human cells (**Figure 1E**).

We next asked whether RNaseH1^S76^ phosphorylation is present at R-loops. We overexpressed a nuclear version, catalytically inactive mutant of GFP-tagged RNaseH1^D210N^ (RNaseH1^D210N^-GFP) in HEK293T cells to avoid R-loop degradation while retaining R-loop association^20^. We IP’ed R-loops using anti-S9.6, which has a high affinity for RNA:DNA hybrids^32^, to enrich for R-loops and associated proteins. RNaseH1^D210N^-GFP was more enriched in S9.6 IP than in IgG IP (**Figure 1F**). Importantly, pS76 was also enriched in RNaseH1^D210N^-expressing cells. These findings suggest that RNaseH1^S76^ phosphorylation occurs at R-loops in human cells.

### RNaseH1 phosphorylation at Ser76 is independent of ATM and ATR kinases

R-loop accumulation in cells was reported to elicit an ATM or ATR responses^14,33–35^. To determine whether pS76 is dependent on ATM and/or ATR kinases, we transiently expressed SFB-RNaseH1^WT^ and treated transfected HEK293T cells with inhibitors targeting either ATM (ATMi, KU-55933) or ATR (ATRi, VE-821) or both. Surprisingly, neither ATMi nor ATRi alone nor combined suppressed pS76 signals (**Figure 1G**) despite their ability to inhibit CPT-induced Chk2 and Chk1 phosphorylation, respectively (**Supplemental Figures S1D-E**). Moreover, inhibiting various kinases including cyclin-dependent kinases did not affect pS76 levels (**Supplementary Figure 1F**). Together, these results hint at a new kinase involved in mediating RNaseH1^S76^ phosphorylation.

### RNaseH1 phosphorylation at Ser76 is mediated by TLK2 kinase

Recent BioID/APEX-based proteomic analyses revealed several kinases as putative R-loop interactors (**Supplementary Figure 1G**)^36,37^. Tousled-like kinase 2 (TLK2) and VRK serine/threonine kinase 1 (VRK1) were implicated in genome maintenance but not in R-loop regulation^24,25,28,29,31,38–40^. To assess whether pS76 is mediated by TLK2 and/or VRK1, we transfected siRNAs targeting either TLK2 or VRK1 in SFB-RNaseH1^WT^-expressing cells. Depletion of TLK2, but not VRK1, reduced pS76 levels (**Figure 1H**). Furthermore, depleting another TLK family member TLK1 alone did not affect pS76 levels (**Figure 1I**). Co-depletion of TLK1 and TLK2 reduced the pS76 levels to a similar extent compared to siTLK2 alone. Importantly, overexpression of GFP-tagged TLK2^WT^, but not kinase-inactive TLK2^D613A^ mutant, rescued pS76 levels in siTLK2-knockdown cells, suggesting that RNaseH1^S76^ phosphorylation is dependent on TLK2 activity (**Figure 1J**). These results demonstrate that TLK2 mediates RNaseH1^S76^ phosphorylation in human cells.

### TLK2 interacts with RPA:RNaseH1 complex at R-loops

TLK2-dependent RNaseH1^S76^ phosphorylation suggests that TLK2 is an interactor of RNaseH1. Indeed, GFP-TLK2^WT^ IP captured SFB-RNaseH1 (**Figure 2A**). The IP of GFP-TLK2^D613A^ enhanced the interaction with SFB-RNaseH1 compared to GFP-TLK2^WT^ (**Figure 2B**). Importantly, endogenous RNaseH1 IP captured endogenous TLK2 (**Figure 2C**). The reverse IP of endogenous TLK2 also captured endogenous RNaseH1 (**Figure 2D**). The TLK2:RNaseH1 interaction was retained in the presence of benzonase, suggesting that the interaction is independent of DNA and RNA. Since TLK2 can dimerize with TLK1, we asked whether TLK2:RNaseH1 interaction is TLK1-dependent. To test this, we IP’ed GFP-tagged, TLK1-binding defective mutant of TLK2, GFP-TLK2^Δ223-267^ and assessed RNaseH1 interaction^28^. GFP-TLK2^Δ223-267^ IP captured SFB-RNaseH1, but not TLK1, to a similar extent as GFP-TLK2^WT^ IP (**Figure 2E**). IP of TLK2-kinase domain alone, GFP-TLK2 ^Δ2-455^, disrupted both its interaction with TLK1 and RNaseH1. Together, these results suggest that TLK2, but not TLK1, interacts with and mediates RNaseH1^S76^ phosphorylation.

**Figure 2.**
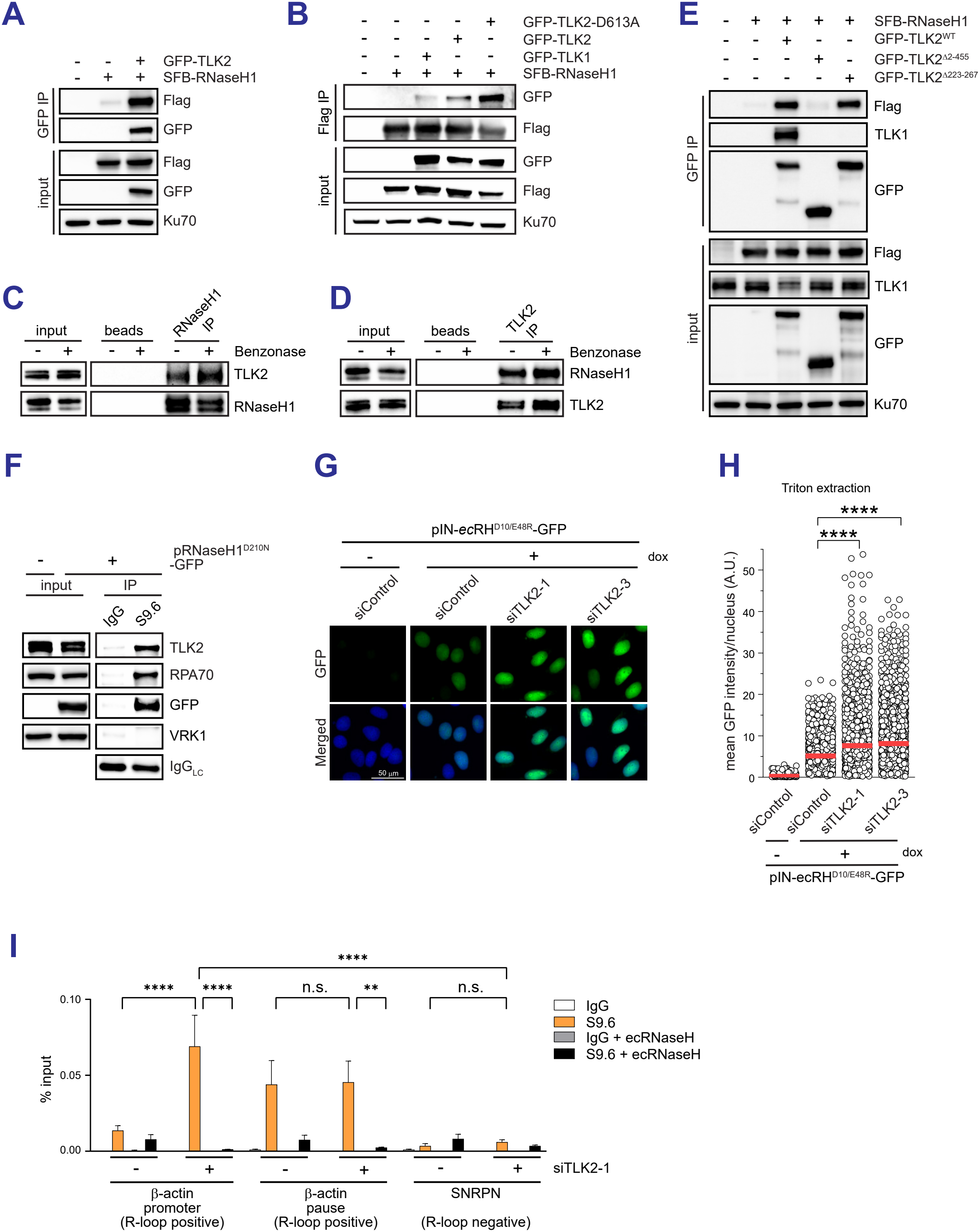
TLK2 interacts with RNaseH1 and suppresses R-loop accumulation. (**A-B**) GFP IP in A and Flag IP in B of indicated plasmids in HEK293T cells prior to immunoblotting. (**C-D**) HEK293T cell extracts were untreated or treated with benzonase and subjected to RNaseH1 IP in C, TLK2 IP in D, or beads alone control. (**E**) GFP-TLK2 wildtype and mutants were co-transfected with SFB-RNaseH1 in HEK293T, followed by GFP IP and western blot. (**F**) S9.6 IP in RNaseH1^D210N^-GFP-overexpressing HEK293T cells. (**G-H**) Doxycycline-inducible *E. coli* RNaseH^D10/E48R^-GFP U2OS cells were transfected with indicated siRNAs for 48h. *E. coli* RNaseH^D10/E48R^-GFP was induced by the addition of doxycycline (400ng/ml, 48h). Triton-extracted, chromatin-bound *E. coli* RNaseH^D10/E48R^-GFP were imaged. Representative images are shown in G. Mean GFP intensity per nucleus was quantified in H (n>1,846). Red lines indicate the mean of the population. (**I**) DRIP-qPCR percent input analysis of indicated loci in siControl or siTLK2-1 HeLa cells (n=3).

Since RPA interacts with RNaseH1 at R-loops^20,41^, we asked whether TLK2 also interacts with RPA. Indeed, GFP-TLK2 IP captured Myc-tagged RPA70, the large subunit of RPA complex (**Supplementary Figure 2A**). Moreover, S9.6 IP, but not IgG IP, pulled down RNaseH1^D210N^-GFP, RPA70, and TLK2, but not VRK1 (**Figure 2F**). These results suggest a three-way interaction between TLK2, RPA, and RNaseH1 at R-loops.

### TLK2 promotes R-loop homeostasis

The association of TLK2 at R-loops prompted us to ask whether TLK2 functions as an R-loop regulator. To test this, we generated U2OS cell lines containing a doxycycline-inducible, GFP-tagged *E. coli* RNaseH inactive mutant, D10R/E48R (*ec*RNaseH^D10/E48R^-GFP)^36^. After triton extraction, chromatin-bound *ec*RNaseH^D10/E48R^-GFP signal was used as an indicator of R-loop levels (**Supplementary Figure S2B**). TLK2 was depleted using two independent siRNA compared to siControl (**Supplementary Figure S2C**). Doxycycline-induced *ec*RNaseH^D10/E48R^-GFP expression was similar in all knockdown conditions measured by western blot and by immunofluorescence in non-triton extracted cells (**Supplementary Figures S2C-D**). Upon triton extraction, siTLK2-depleted cells resulted in higher chromatin-bound *ec*RNaseH^D10/E48R^-GFP compared to siControl (**Figures 2G-H**). Similar results were observed in HeLa cell lines containing a doxycycline-inducible, GFP-tagged *ec*RNaseH^D10/E48R^-GFP (**Supplementary Figures S2E-F**). Moreover, the depletion of TLK2 induced higher RPA32 pS33 levels (**Supplementary Figure S2G**). Overexpression of the catalytic domain of the RNA:DNA hybrid resolving helicase, Senataxin (SETX), reduced RPA32 pS33 levels in TLK2-depleted cells, suggesting that the increase in RPA32 pS33 in TLK2-depleted cells is due to R-loops.

To corroborate the immunostaining experiments, we used DNA:RNA IP followed by quantitative PCR (DRIP-qPCR) to analyze R-loop levels at known R-loop loci upon TLK2 depletion (**Figure 2I**)^20,42,43^. TLK2 depletion significantly increased R-loop levels at *β-ACTIN* promoter, but not at the termination pause site of *β-ACTIN* locus, suggesting that TLK2 may regulate R-loops at gene promoter regions. Taken together, these results highlight TLK2 as a new regulator of R-loops in human cells.

### RNaseH1 binding to R-loops promotes TLK2 interaction and subsequent RNaseH1^S76^ phosphorylation

Since RPA promotes RNaseH1 association to R-loops^20^, RPA may facilitate RNaseH1 interaction with TLK2 and RNaseH1^S76^ phosphorylation. Taking advantage of an RPA-binding defective mutant of RNaseH1^20^, RNaseH1^R57A^, we asked whether disrupting RPA:RNaseH1 interaction impairs TLK2 interaction with RNaseH1. While GFP-RNaseH1^R57A^ IP disrupted RPA interaction, it retained similar TLK2 interaction as GFP-RNaseH1^WT^ IP, suggesting that TLK2:RNaseH1 interaction is independent of RPA interaction (**Figure 3A**). Moreover, GFP-RNaseH1^R57A^ mutant exhibited robust pS76 to a similar level as GFP-RNaseH1^WT^, suggesting that RPA:RNaseH1 interaction is dispensable for RNaseH1^S76^ phosphorylation.

**Figure 3.**
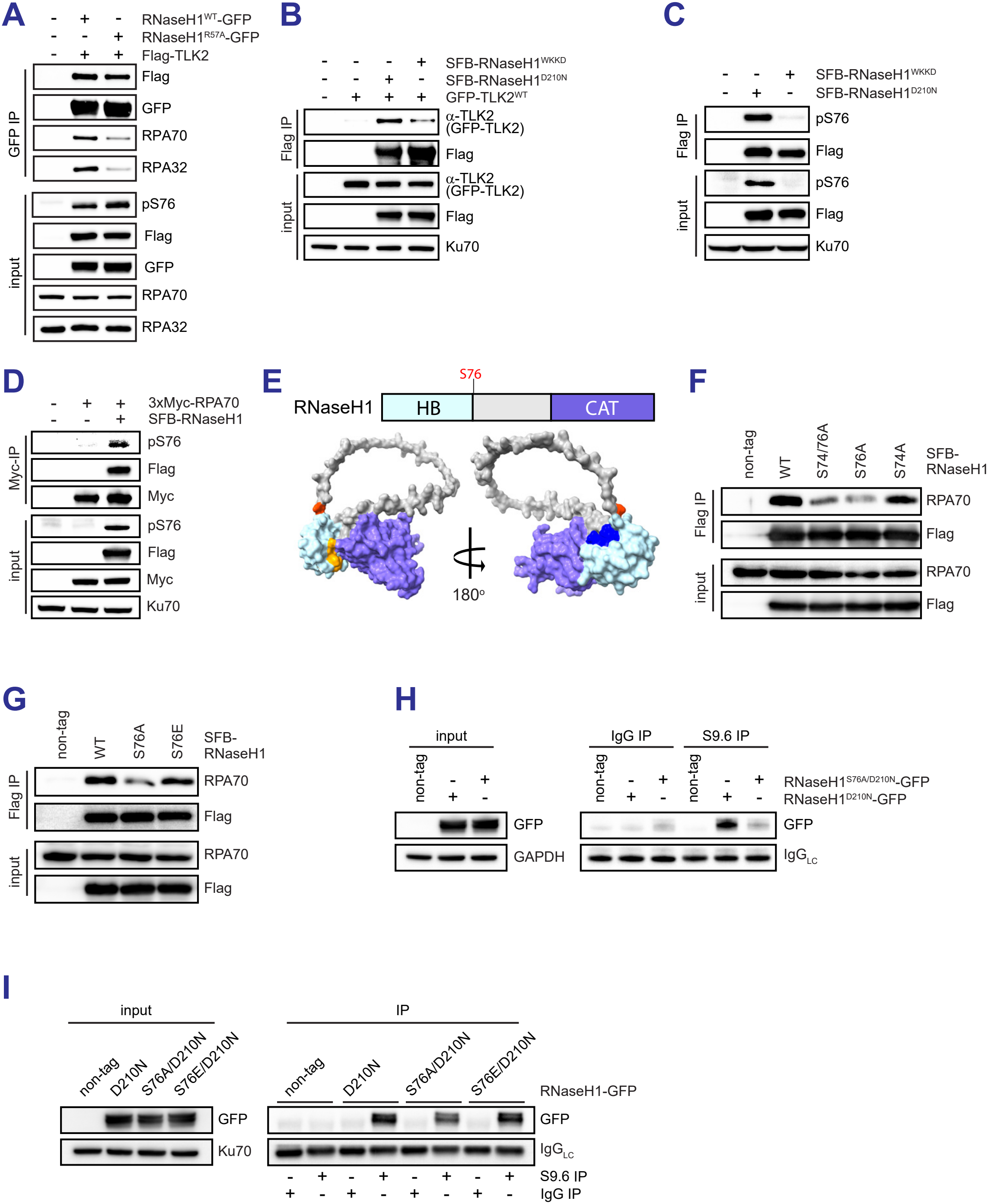
RNaseH1^S76A^ fails to associate with R-loops and impairs RPA interaction. (**A-D**) HEK293T cells were transfected with indicated plasmids. Cell lysates were subjected to GFP IP in A, Flag IP in B and C, and Myc IP in D followed by immunoblotting using indicated antibodies. (**E**) AlphaFold prediction of human RNaseH1 structure. HB and CAT domains are colored in cyan and purple. Orange denotes RNA:DNA hybrid binding region within the HB domain. Blue indicates the basic ridge binding region with RPA^20^. Red indicates Ser76. (**F-G**) HEK293T cells expressing SFB-RNaseH1 wildtype and mutants were subjected to Flag IP and western blot using indicated antibodies. (**H-I**) HEK293T expressing indicated RNaseH1-GFP plasmids were subjected to IgG or S9.6 IP, followed by immunoblots using indicated antibodies.

RNaseH1 binds to RNA:DNA hybrids and resolves R-loops. We next asked whether TLK2:RNaseH1 interaction depends on RNaseH1’s ability to associate with R-loops. SFB-RNaseH1^D210N^ IP captured GFP-TLK2 (**Figure 3B**). Surprisingly, R-loop binding defective mutant, SFB-RNaseH1^WKKD^ (W43/K59/K60-A, D210N) IP reduced GFP-TLK2 interaction. Consistent with the disruption of TLK2:RNaseH1 interaction, pS76 levels were only detected in SFB-RNaseH1^D210N^-, but not in SFB-RNaseH1^WKKD^-expressing cells (**Figure 3C**). These results suggest a forward mechanism where RNaseH1 binding to R-loops promotes its interaction with TLK2 and subsequent Ser76 phosphorylation.

### RNaseH1^S76A^ fails to associate with R-loops and impairs RPA interaction

Having established that RNaseH1^S76^ phosphorylation is dependent on its ability to associate with R-loops, we next asked whether RNaseH1 phosphorylation could influence its interaction with RPA. To determine whether pS76 is present in RPA:RNaseH1 complex, we co-transfected 3xMyc-RPA70 and SFB-RNaseH1^WT^ in HEK293T cells for co-IP experiment. 3xMyc-RPA70 IP captured SFB-RNaseH1, as previously reported (**Figure 3D**)^20^. Interestingly, pS76 was also detected in the same complex, suggesting the presence of RNaseH1^S76^ phosphorylation in the RPA:RNaseH1 complex. We previously found that RPA interacts with the R57 of RNaseH1 at the hydrophobic pocket within the RNaseH1’s HB domain away from its RNA:DNA hybrid binding surface. Unfortunately, the HB domain structure lacks Ser76. Using AlphaFold prediction modeling^44,45^, the RPA binding pocket and Ser76 of RNaseH1 are in close proximity (**Figure 3E**, RPA pocket colored in blue; S76 colored in red). This suggests that RNaseH1^S76^ phosphorylation could influence RPA:RNaseH1 interaction. Indeed, SFB-RNaseH1^S76A^ IP, but not SFB-RNaseH1^WT^ or SFB-RNaseH1^S74A^, reduced RPA interaction (**Figure 3F**). The SFB-RNaseH1^S74/76A^ IP did not further reduce RPA:RNaseH1 interaction compared to SFB-RNaseH1^S76A^. Notably, IP of the SFB-RNaseH1^S76E^ phospho-mimic mutant rescued RPA interaction (**Figure 3G**). These results suggest a cooperation between the hydrophobic pocket and S76 phosphorylation site of RNaseH1 to promote its interaction with RPA.

It is possible that the inability of RNaseH1^S76A^ phospho-mutant to interact with RPA is due to its failure to associate to R-loops. To test this possibility, we performed S9.6 IP in GFP-RNaseH1^D210N^– and GFP-RNaseH1^S76A/D210N^-transfected cells. RNaseH1^S76A/D210N^ mutant failed to associate with R-loops in S9.6 IP compared to RNaseH1^D210N^ mutant (**Figure 3H**). In contrast, S9.6 IP pulled down GFP-RNaseH1^S76E/D210N^ to a similar extent as GFP-RNaseH1^D210N^ (**Figure 3I**). These results suggest that RNaseH1^S76^ phosphorylation promotes its association to R-loops to facilitate its interaction with RPA.

### RNaseH1^S76A^ fails to suppress R-loops and associated genomic instability

To determine the functional consequence of RNaseH1^S76^ phosphorylation in cells, we generated U2OS cell lines that doxycycline inducibly express C-terminal Flag-tagged RNaseH1^WT^ (RNaseH1^WT^-Flag) or RNaseH1^S76A^ (RNaseH1^S76A^-Flag). As previously reported, the inhibition of PARP1/2 enzymes by olaparib (PARPi) increased R-loop accumulation indicated by elevated S9.6 foci^46,47^ (**Figures 4A-B**). RNaseH1^WT^-Flag overexpression, but not RNaseH1^S76A^-Flag, reduced PARPi-induced S9.6 foci, confirming the suppression of PARPi-induced R-loops by RNaseH1. If RNaseH1^S76^ phosphorylation is important in R-loop suppression, then the RNaseH1^S76A^ mutant would fail to suppress R-loop-associated genomic instability caused by PARP1/2 inhibition. In PARPi-treated condition, the signals of phosphorylated H2AX (γH2AX) were significantly higher compared to DMSO-treated conditions (**Figures 4C-E**). RNaseH1^WT^-Flag overexpression, but not RNaseH1^S76A^-Flag, suppressed PARPi-induced γH2AX (**Figures 4C-E**). We extended this observation using doxycycline inducible expression of C-terminal GFP-tagged RNaseH1 system. Again, in contrast to RNaseH1^WT^-GFP, RNaseH1^S76A^-GFP failed to suppress PARPi-induced γH2AX (**Supplementary Figures 3A-B**). Moreover, RNaseH1^S76A^-GFP, but not RNaseH1^WT^-GFP, also failed to suppress Pladienolide B-induced S9.6 signals^20^ (**Supplementary Figure 3C**). Together, these results demonstrate that RNaseH1^S76^ phosphorylation plays a critical role in resolving R-loops and suppressing R-loop-associated genomic instability.

**Figure 4.**
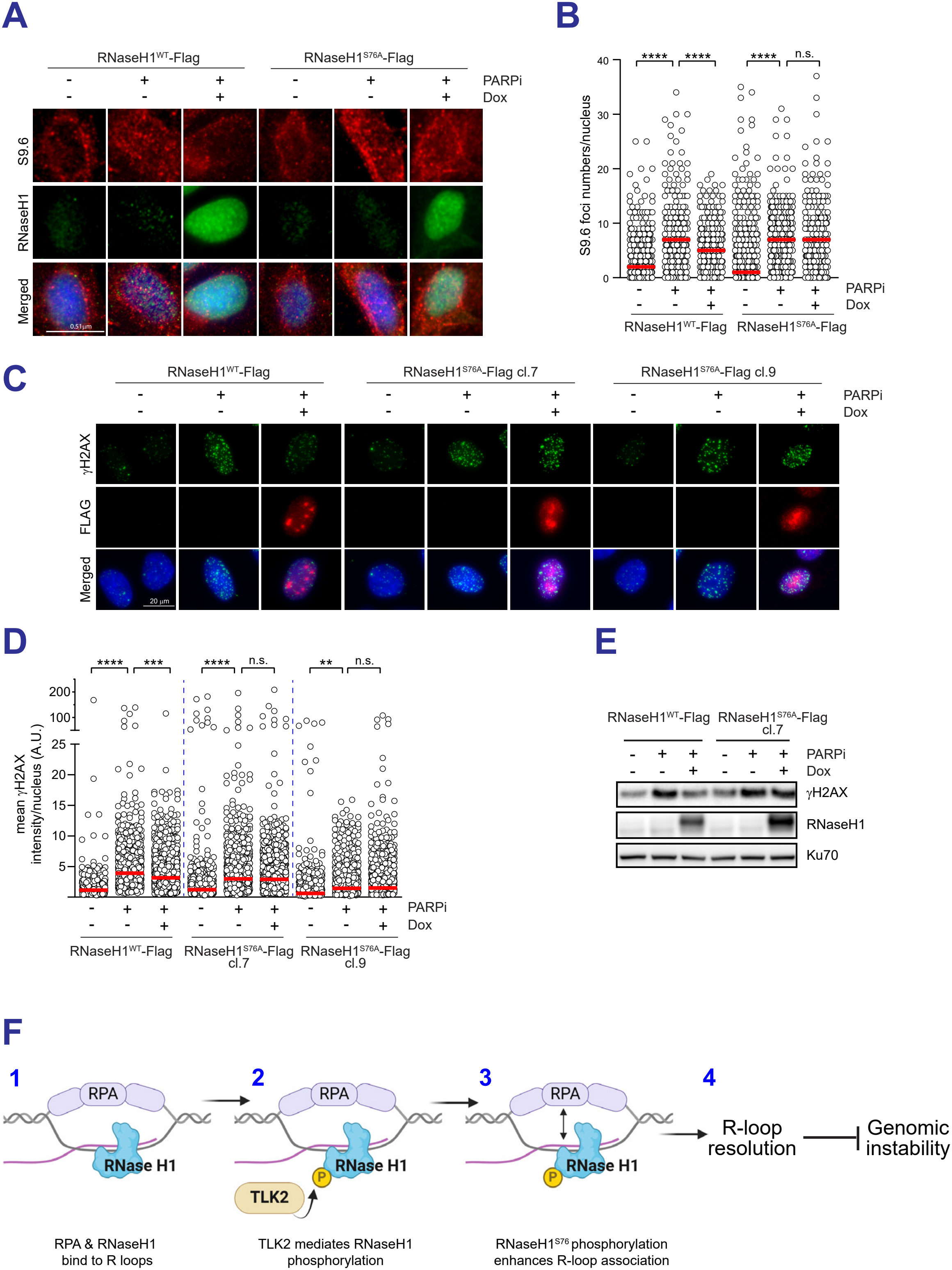
RNaseH1^S76A^ fails to suppress R-loops and associated genomic instability. (**A-B**) Doxycycline-inducible Flag-tagged RNaseH1^WT^ and RNaseH1^S76A^ U2OS cells were treated with DMSO or olaparib (PARPi, 5µM, 16h). RNaseH1^WT^-Flag and RNaseH1^S76A^-Flag expressions were induced by doxycycline (400ng/ml, 24h). Representative S9.6 images are shown in A. Quantification of S9.6 foci per nucleus is shown in B (n>305). Red lines indicate the means of each population. (**C-D**) Cells were treated as in A. Representative γH2AX images are shown in C. Mean of γH2AX intensity per nucleus in each population was quantified (n>1,052) in D. Red lines indicate the means of each population. (**E**) Immunoblots using indicated antibodies for samples in A. (**F**) A model illustrating how TLK2 and RNaseH1 promote R-loop resolution. See discussion for details.

## DISCUSSION

Here, we establish a new role for TLK2 in R-loop regulation by interacting with and mediating RNaseH1 phosphorylation at Ser76 to suppress R-loops and associated genomic instability. Moreover, RNaseH1^S76^ phosphorylation is independent of ATM and ATR kinases, highlighting a novel phosphorylation circuitry beyond the canonical DNA damage response pathways.

The ssDNA-binding protein RPA was reported to interact with and stimulate RNaseH1 activity to effectively resolve R-loops in human cells^20^. However, the regulation of this RPA:RNaseH1 interaction remains unclear. Here, we provide additional mechanistic insight into RNaseH1 function at R-loops (**Figure 4F**). First, RPA and RNaseH1 recognize R-loops by binding to the displaced ssDNA and the RNA:DNA hybrids within R-loops, respectively (Step 1). Upon R-loop binding, RNaseH1 interacts with TLK2 kinase, which subsequently mediates RNaseH1 phosphorylation at Ser76, enhancing its R-loop association (Step 2). Phosphorylated RNaseH1^S76^ then promotes its interaction with RPA, facilitating R-loop resolution and preventing associated genomic instability (Step 3). RNaseH1 interacts with RPA through its basic ridge within the HB domain^20^. Disrupting this interface impairs RNaseH1’s ability to interact with RPA and, ultimately, to suppress R-loop accumulation (Step 4). Although Ser76 is located outside the HB domain (**Figure 3E**), AlphaFold modeling of RNaseH1 suggests that Ser76 is in close proximity to the basic ridge, hinting at a potential cooperation between these two sites. Indeed, RNaseH1^S76A^ also disrupts its interaction with RPA, similar to the RNaseH1^R57A^ basic ridge mutant. These results suggest that TLK2-dependent phosphorylation at Ser76 may reinforce RNaseH1’s interaction with RPA via the basic ridge interface.

While our results show that TLK2:RNaseH1 interaction and subsequent RNaseH1^S76^ phosphorylation requires RNaseH1’s binding to R-loops, how TLK2 recognizes and associates with R-loops remains unclear. A straightforward model would be that RNaseH1 directly recruits TLK2 to R-loops. However, additional mechanisms may also be involved. First, we observed that TLK2 interacts with RPA. Since RPA is a sensor of R-loops^20^, RPA may recruit TLK2 to R-loops before RNaseH1 binding. Second, TLK2:RNaseH1 interaction may occur at stalled replication forks to resolve transcription-replication conflicts. Consistent with this notion, TLK2 was reported to interact with PCNA at damaged sites^28^. Third, TLK2 plays an important role in the histone H3.3 deposition to promote transcription^24^. It is plausible that TLK2 is already present at gene promoters. In cases where RNA polymerase II stalls, leading to R-loop formation, RNaseH1 may associate with R-loops in the vicinity of TLK2. In line with this notion, inactive RNaseH1 preferentially binds to R-loops at gene promoters detected by R-ChIP-seq^48–50^. This would place TLK2 and RNaseH1 at the same regions, facilitating their interaction. Future studies are necessary to pinpoint the precise mechanisms by which TLK2 senses R-loops.

Although our study focuses on RNaseH1 phosphorylation at Ser76 in R-loop regulation, we also identified additional phosphorylation sites on RNaseH1 (**Figure 1A**), suggesting the potential existence of multiple phosphorylated RNaseH1 species involved in R-loop regulation. This hypothesis is supported by the observation that RNaseH1 exhibits multiple isoelectric points^21^, indicative of multiple phosphorylation sites. Furthermore, RNaseH1^S76A^ appears to diminish phosphorylation at Ser74 and Ser80. Whether RNaseH1^S76^ phosphorylation alone or in combination with other phosphorylation sites influences TLK2 and/or RNaseH1 function warrants further investigation. Future biochemical studies will be necessary to evaluate how RNaseH1 phosphorylation contributes to its affinity and activity at R-loops.

To date, human RNaseH1 has become a widely used tool for detecting and assessing R-loops^48,51–53^. The expression of catalytically inactive RNaseH1 mutant or the HB domain alone has been employed to assess R-loop levels by immunocytochemistry and R-loop mapping strategies. Our findings that RNaseH1 phosphorylation is crucial for its association with R-loops highlight the need to reevaluate the binding efficiency of phosphorylated RNaseH1 in these contexts. For instance, it has been reported that RNaseH1 binds to R-loop regions distinct from those detected by the S9.6 antibody, which also recognizes RNA:DNA hybrids^49,50,52,54^. Whether RNaseH1 binding to different R-loop loci across the genome is influenced by its phosphorylation status requires further investigation. In addition, future development of phospho-mimic RNaseH1 as a tool for the detection and quantification of R-loops may be necessary to enhance our ability to detect and to study R-loop biology in both normal and disease contexts. Finally, RNaseH1 overexpression is the gold standard for suppressing R-loops and associated genomic instability in cells, allowing researchers to infer the involvement of putative factors in R-loop regulation. Our study highlights that TLK2-dependent RNaseH1 phosphorylation at Ser76 is critical for effective R-loop suppression. This new information suggests the need to assess TLK2 expression level and/or activity in cells to ensure effective RNaseH1 function.

Our results suggest that targeting TLK2 may represent a promising anti-cancer strategy to exploit R-loop-associated vulnerabilities. Preclinical studies have reported preferential sensitivities to ATR and PARP inhibitors in an R-loop dependent manner in myelodysplastic syndromes, acute myeloid leukemias, and solid tumors^35,47,55–58^. TLK2 overexpression has been reported in many different cancers^25,38,38,59–61^, further supporting this potential therapeutic strategy. In addition, TLK2 inhibition has been reported to induce inflammation, which may render cells more susceptible to immunotherapy approaches^38,62^. Notably, processed RNA:DNA hybrids could act as immunogenic species in the cytoplasm, which in turn activate the innate immune response^63^. Thus, the link between TLK2 inhibition and immune response activation in cancer cells may be due to accumulated cytoplasmic R-loops, warranting further investigation.

## Figure Legends

**Supplementary Figure S1.**
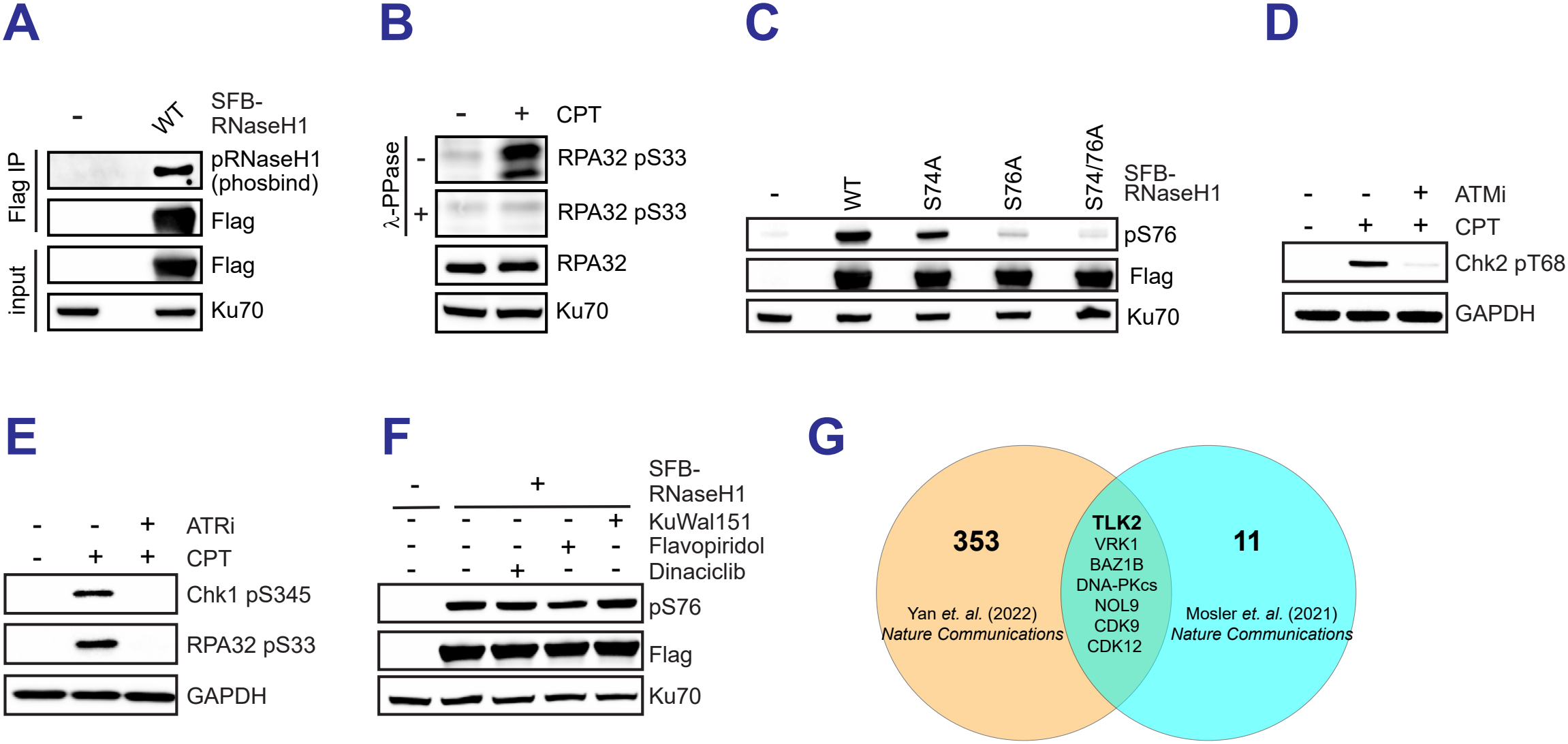
TLK2 mediates RNaseH1 phosphorylation at Ser76. (**A**) Phosbind detection of SFB-RNaseH1 IP. (**B**) HEK293T cells were treated with CPT (10µM, 1h). Cell extracts were run in duplicate on the same SDS-PAGE gel. Membranes were left untreated or treated with phosphatase prior to immunoblot using indicated antibodies. (**C**) Immunoblot of SFB-RNaseH1 wildtype and mutant total lystates in HEK293T cells. (**D-E**) HEK293T cells were treated with DMSO or CPT (10µM, 1h) in the presence or absence of ATMi (KU-55933, 10µM, 1h in D) or ATRi (VE-821, 10µM, 1h in E). (**F**) SFB-RNaseH1-expressing HEK293T cells were treated with indicated inhibitors (10µM, 1h). (**G**) Overlapping kinase candidates associated with R-loops from two independent proteomic data^36,37^.

**Supplementary Figure S2.**
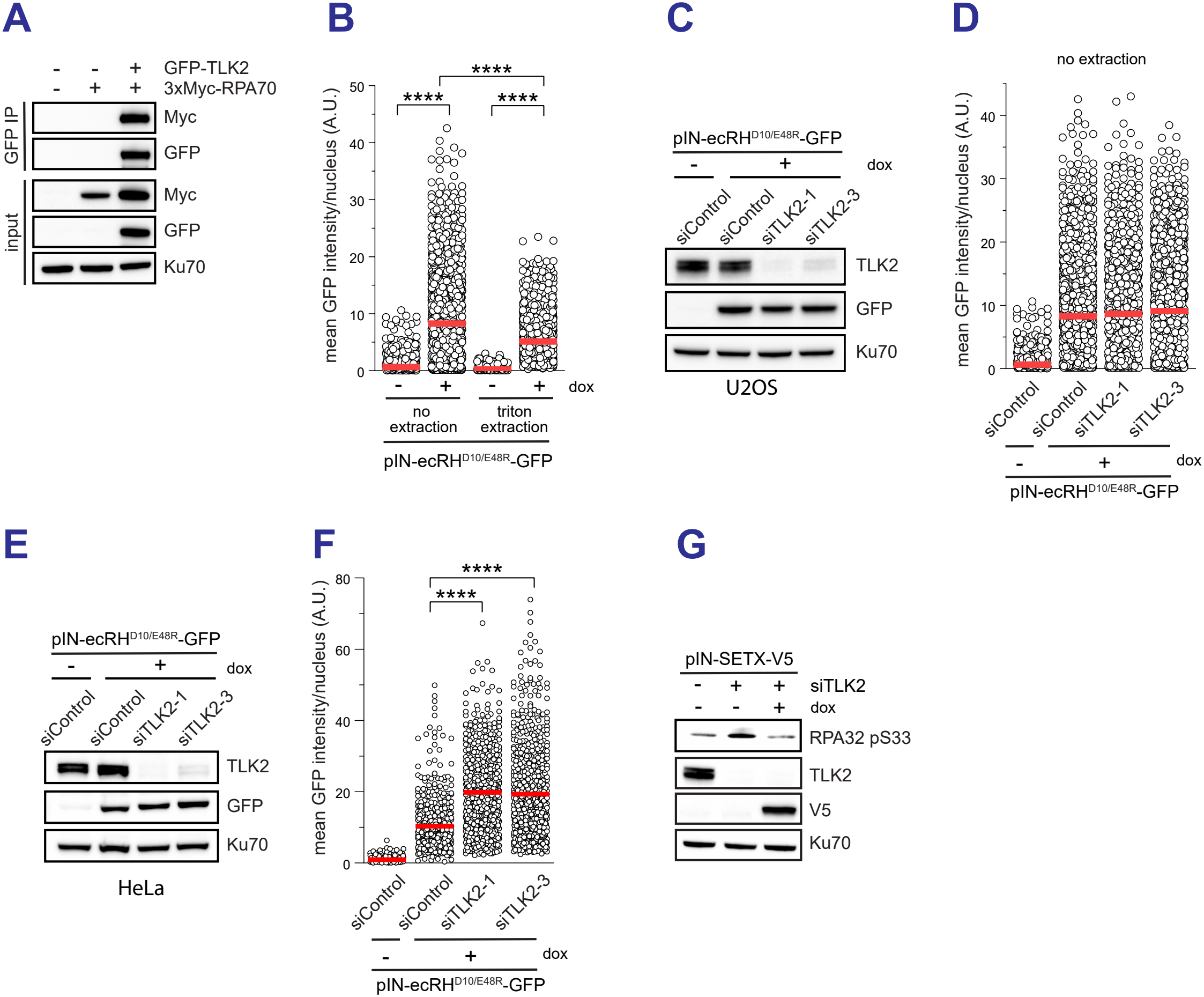
TLK2 interacts with RNaseH1 and suppresses R-loop accumulation. (**A**) GFP-TLK2 was co-transfected with or without 3xMyc-RPA70 in HEK293T cells, followed by GFP IP and immunoblot using indicated antibodies. (**B**) Mean GFP intensity per nucleus of doxycycline-inducible *E. coli* RNaseH^D10/E48R^-GFP U2OS cells in absence or presence of triton extraction condition (n>1,932). Red lines indicate the means of the population. *E. coli* RNaseH^D10/E48R^-GFP was induced by the addition of doxycycline (400ng/ml, 48h). (**C-D**) Doxycycline-inducible *E. coli* RNaseH^D10/E48R^-GFP U2OS cells were transfected with indicated siRNAs for 48h. *E. coli* RNaseH^D10/E48R^-GFP was induced by the addition of doxycycline (400ng/ml, 48h). Immunoblot of indicated proteins is shown in C (related to Figures 2G-H). Quantification of mean GFP intensity per nucleus in no-extraction condition is shown in D (n>1,283). Red lines indicate the means of each population. (**E-F**) Doxycycline-inducible *E. coli* RNaseH^D10/E48R^-GFP HeLa cells were transfected with indicated siRNAs for 48h. *E. coli* RNaseH^D10/E48R^-GFP was induced by the addition of doxycycline (400ng/ml, 48h). Immunoblot using indicated antibodies is shown in E. Quantification of mean GFP intensity per nucleus in triton-extracted samples is shown in F (n>547). Red lines indicate the means of each population. (**G**) Doxycycline-inducible SETX-V5 HeLa cells were transfected with indicated siTLK2 for 48h. SETX-V5 was induced by the addition of doxycycline (400ng/ml, 48h). Western blot was performed using indicated antibodies.

**Supplementary Figure S3.**
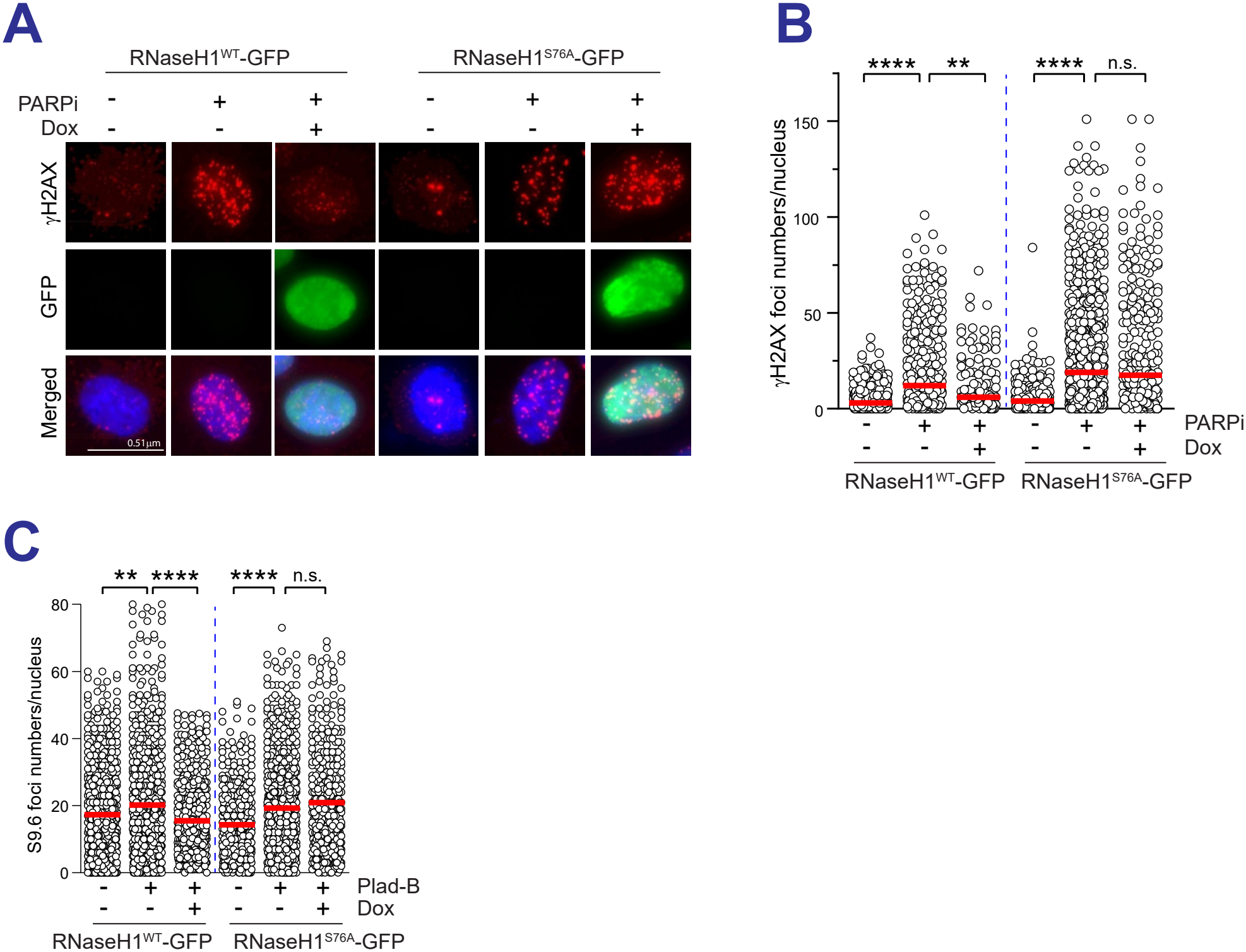
RNaseH1^S76A^ fails to suppress R-loops and associated genomic instability. (**A-B**) Doxycycline-inducible GFP-tagged RNaseH1^WT^ and RNaseH1^S76A^ U2OS cells were treated with DMSO or olaparib (PARPi, 5 µM, 16h). RNaseH1^WT^-GFP and RNaseH1^S76A^-GFP were induced by the addition of doxycycline (400ng/ml, 24h). Representative γH2AX images are shown in A. γH2AX foci per nucleus in each population were quantified (n>203) in B. Red lines indicate the means of each population. (**C**) Doxycycline-inducible RNaseH1^WT^-GFP and RNaseH1^S76A^-GFP U2OS cells were treated with DMSO or Pladienolide B (3nM, 6h). RNaseH1^WT^-GFP and RNaseH1^S76A^-GFP were induced with the addition of doxycycline (400ng/ml, 24h). Quantification of S9.6 foci per nucleus is shown in C (n>409). Red lines indicate the means of each population.

**Supplementary Table S1.**
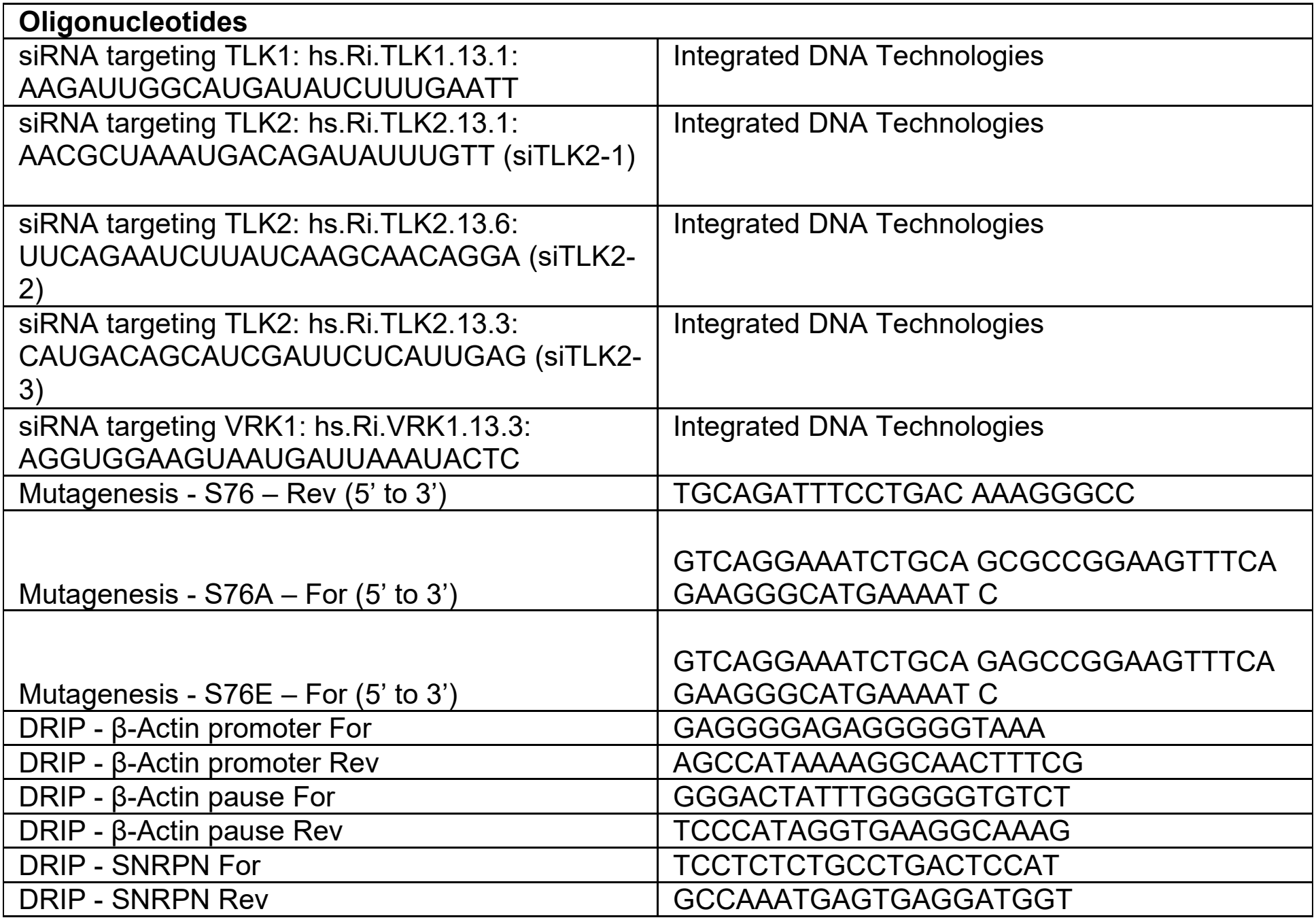
Oligonucleotide sequences used in this study.

**Supplementary Table S2.**
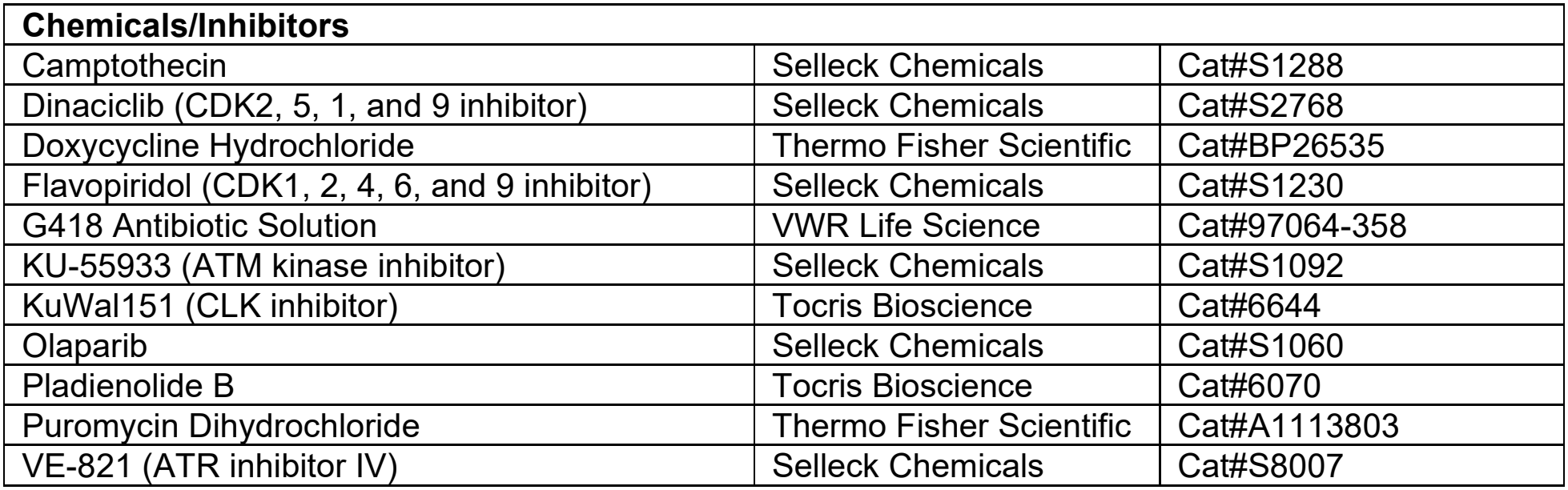
List of chemicals and inhibitors used in this study.

| **Chemicals/Inhibitors** |  |  |
|---|---|---|
| Camptothecin | Selleck Chemicals | Cat#S1288 |
| Dinaciclib (CDK2, 5, 1, and 9 inhibitor) | Selleck Chemicals | Cat#S2768 |
| Doxycycline Hydrochloride | Thermo Fisher Scientific | Cat#BP26535 |
| Flavopiridol (CDK1, 2, 4, 6, and 9 inhibitor) | Selleck Chemicals | Cat#S1230 |
| G418 Antibiotic Solution | VWR Life Science | Cat#97064-358 |
| KU-55933 (ATM kinase inhibitor) | Selleck Chemicals | Cat#S1092 |
| KuWal151 (CLK inhibitor) | Tocris Bioscience | Cat#6644 |
| Olaparib | Selleck Chemicals | Cat#S1060 |
| Pladienolide B | Tocris Bioscience | Cat#6070 |
| Puromycin Dihydrochloride | Thermo Fisher Scientific | Cat#A1113803 |
| VE-821 (ATR inhibitor IV) | Selleck Chemicals | Cat#S8007 |

**Supplementary Table S3.** List of plasmids used in this study.

| **Plasmids** |  |  |
|---|---|---|
| 3xMyc-RPA70 | This study | N/A |
| Flag-TLK2 | This study | N/A |
| GFP-RNaseH1<sup>WT</sup> | This study | N/A |
| GFP-RNaseH1<sup>D210N</sup> | This study | N/A |
| GFP-RNaseH1<sup>R57A</sup> | This study | N/A |
| GFP-RNaseH1<sup>S76A/D210N</sup> | This study | N/A |
| GFP-RNaseH1<sup>S76E/D210N</sup> | This study | N/A |
| GFP-TLK1<sup>WT</sup> | West et al. (2024)<sup>28</sup> | N/A |
| GFP-TLK2<sup>WT</sup> | West et al. (2024)<sup>28</sup> | N/A |
| GFP-TLK2<sup>D613A</sup> | West et al. (2024)<sup>28</sup> | N/A |
| GFP-TLK2<sup>Δ2-455</sup> | West et al. (2024)<sup>28</sup> | N/A |
| GFP-TLK2<sup>Δ223-267</sup> | West et al. (2024)<sup>28</sup> | N/A |
| pCMV-VSV-G | Addgene | RRID: Addgene_8454 |
| pCMV-dR8.2 dVPR | Addgene | RRID: Addgene_8455 |
| pDEST-SFB | Nguyen et al. (2017)<sup>20</sup> | N/A |
| pDonor221 | Nguyen et al. (2017)<sup>20</sup> | N/A |
| pDONR223-TLK2 | Addgene | RRID: Addgene_23629 |
| pInducer20 | Addgene | RRID: Addgene_44012 |
| pInducer20-ecRNaseH1<sup>D10/E48R</sup>-GFP | This study | N/A |
| pInducer20-RNaseH1<sup>WT</sup>-GFP | Nguyen et al. (2017)<sup>20</sup> | N/A |
| pInducer20-RNaseH1<sup>S76A</sup>-GFP | This study | N/A |
| pInducer20-SETX-V5 | This study | N/A |
| pLIX_403 | Addgene | RRID: Addgene_41395 |
| pLIX_403-RNaseH1<sup>WT</sup>-Flag | This study | N/A |
| pLIX_403-RNaseH1<sup>S76A</sup>-Flag | This study | N/A |
| SFB-GFP | Nguyen et al. (2017)<sup>20</sup> | N/A |
| SFB-RNaseH1<sup>WT</sup>-Flag | This study | N/A |
| SFB-RNaseH1<sup>S74A</sup>-Flag | This study | N/A |
| SFB-RNaseH1<sup>S76A</sup>-Flag | This study | N/A |
| SFB-RNaseH1<sup>S74/S76A</sup>-Flag | This study | N/A |
| SFB-RNaseH1<sup>S76E</sup>-Flag | This study | N/A |
| SFB-RNaseH1<sup>D210N</sup>-Flag | This study | N/A |
| SFB-RNaseH1<sup>WKKD</sup>-Flag | This study | N/A |

**Supplementary Table S4.** List of antibodies used in this study.

| **Antibodies** |  |  |
|---|---|---|
| Mouse monoclonal anti-DNA-RNA Hybrid [S9.6] | Antibodies Incorporated | Protein A purified from hybridoma S9.6 |
| Mouse monoclonal anti-Flag (clone M2) | Sigma-Aldrich | Cat#F1804; RRID: AB_262044 |
| Mouse monoclonal anti-Ku70 (clone 1.5) | GeneTex | Cat#GTX70271; RRID: AB_372048 |
| Mouse monoclonal anti-phospho-histone H2A.X (Ser139) (clone JBW301) | Millipore | Cat#05-636; RRID: AB_309864 |
| Mouse monoclonal anti-RPA2 (clone 9H8) | Thermo Fisher Scientific | Cat#MA1-26418; RRID: AB_795362 |
| Mouse monoclonal anti-V5 (clone SV5-Pk1) | Thermo Fisher Scientific | Cat#R960-25; RRID: AB_2556564 |
| Mouse monoclonal anti-VRK1 (clone 1F6) | Cell Signaling Technology | Cat#3307; RRID: AB_2272975 |
| Mouse monoclonal IgG2a isotype control (clone E5Y6Q) | Cell Signaling Technology | Cat#61656; RRID: AB_2799613 |
| Rabbit monoclonal anti-GAPDH (clone D16H11) | Cell Signaling Technology | Cat#5174; RRID: AB_10622025 |
| Rabbit monoclonal anti-phospho-Chk1 (S345) (clone 133D3) | Cell Signaling Technology | Cat#2348; RRID: AB_331212 |
| Rabbit monoclonal anti-phospho-histone H2A.X (Ser139) (clone 20E3) | Cell Signaling Technology | Cat#9718; RRID: AB_2118009 |
| Rabbit polyclonal anti-GFP | Thermo Fisher Scientific | Cat#A-11122; RRID: AB_221569 |
| Rabbit polyclonal anti-IBP160 | Thermo Fisher Scientific | Cat#A302-547A; RRID: AB_1998964 |
| Rabbit polyclonal anti-c-Myc | Sigma-Aldrich | Cat#C3956; RRID: AB_439680 |
| Rabbit polyclonal anti-phospho-Chk2 (Thr68) | Cell Signaling Technology | Cat#2661; RRID: AB_331479 |
| Rabbit polyclonal anti-phospho RPA32 (Ser4/Ser8) | Thermo Fisher Scientific | Cat#A300-245A; RRID: AB_210547 |
| Rabbit polyclonal anti-phospho RPA32 (Ser33) | Thermo Fisher Scientific | Cat#A300-246A; RRID: AB_2180847 |
| Rabbit polyclonal anti-phosphorylated RNaseH1<sup>S76</sup> (pS76) | This study | N/A |
| Rabbit polyclonal anti-RNaseH1 | Proteintech | Cat#15606-1-AP; RRID: AB_2238624 |
| Rabbit polyclonal anti-RPA70 | Thermo Fisher Scientific | Cat#A300-241A; RRID: AB_2180681 |
| Rabbit polyclonal anti-senataxin | Novus | Cat#NB100-57542; RRID: AB_922411 |
| Rabbit polyclonal anti-TLK1 | Cell Signaling Technology | Cat#4125; RRID: AB_2203885 |
| Rabbit polyclonal anti-TLK2 | Thermo Fisher Scientific | Cat#A301-257A; RRID: AB_890676 |
| Rabbit polyclonal IgG isotype control | Cell Signaling Technology | Cat#2729; RRID: AB_1031062 |

## Resource availability

### Lead contact

Further information and requests for resources and reagents should be directed to the lead contact, Dr. Hai Dang Nguyen.

## Materials availability

All unique reagents generated in this study are available from the lead contact upon request.

## Data and code availability

Any additional information required to reanalyze the data reported in this paper is available from the lead contact upon request.

## Methods

### Cell lines

Human cell lines and their derivatives used in this study are reported in the Key Resources Table. HeLa (ATCC, Cat#CCL-2), HEK293T (Takara Bio, Cat#632180) and U2OS (ATCC, Cat#HTB-96) cells were grown in Dulbecco’s modified Eagle’s medium (DMEM) supplemented with 10% heat-inactivated fetal bovine serum, 2mM L-Glutamine (Gibco, Cat#25030081) and 100U/mL penicillin/streptomycin (Gibco, Cat#15140122), and maintained at 37°C in a humidified cell culture incubator with 5% CO2. The transfection reagent Lipofectamine RNAiMAX (ThermoFisher Scientific, Cat#13778150) was used for siRNA transfection (4nM of each siRNA). The siRNA sequences are shown in **Supplementary Table S1**. Transfection of plasmid DNA to HEK293T cells was carried out by the calcium phosphate transfection method. The HeLa– and U2OS-derived cell lines that inducibly express nuclear RNaseH1 wildtype or its mutant derivatives were generated by lentiviral infection and G418 (800μg/ml) selection. Typically, RNaseH1 expression was induced by doxycycline (400ng/ml) for 24-48h for experiments unless otherwise noted. The chemicals/inhibitors used in this study are shown in **Supplementary Table S2**.

### Plasmids

All C-terminal Flag-tagged RNaseH1 (the M27 form) wildtype and mutant fragments flanked at attB1/B2 sites were synthesized by Gene Universal. Fragments were cloned into pDONOR221 plasmid by Gateway BP Clonase II reaction (Thermo Fisher Scientific, Cat#11789020). The resulting pENTRY plasmids were swapped into appropriate pLIX_403 and pDEST-SFB destination plasmids. For C-terminal GFP-tagged RNaseH1-M27 series, the S76A and S76E mutations were generated by site-directed mutagenesis using S76A-For or S76E-For with S76-Rev primers using pDONOR221-RNaseH1-GFP plasmid and subsequently swapped into pINDUCER20 plasmid by Gateway LR Clonase II reaction (Thermo Fisher Scientific, Cat#11791020). The primer sequences for mutagenesis are shown in **Supplementary Table S1**. All plasmids were confirmed by Plasmidsaurus sequencing. All plasmids used in this study are shown in **Supplementary Table S3**.

### AlphaFold prediction

Human RNaseH1 structure was obtained from AlphaFold Protein Structure Database (AF-060930-F1-v4)^44,45^. AlphaFold structure of RNaseH1 in **Figure 3F** was visualized by ChimeraX software^64^.

### Lentivirus production and transduction

Lentivirus production was performed using calcium phosphate transfection. HEK293T cells were seeded on a 10cm tissue culture plate and allowed to adhere for 16h. Cells were transfected with expression plasmid (10µg) along with pCMV-VSV-G (10µg, Addgene_8454) and pCMV-dR8.2 dvpr (10µg, Addgene_8455) using ProFection® Mammalian Transfection System (Promega, Cat#E1200). Supernatants containing lentiviral particles were collected at 72h post-transfection. Lentivirus transduction was performed using the spinoculation method in the presence of Polybrene Transfection Reagent (10µg/mL, Millipore, Cat#TR-1003-G).

### Immunoprecipitation (IP)

HEK293T cell lines were transfected with various plasmids (10µg) using calcium phosphate and collected in 72h post-transfection. Cells were lysed in NETN buffer (150mM NaCl, 50mM Tris at pH 7.5, 0.5% NP-40, 1mM PMSF, 5mM NaF, 1mM Na3VO4, 1mM DTT, 1x protease inhibitor) for 30 min. Subsequently, cell lysates were sonicated, followed by centrifugation at 15,000 g for 20 min to remove cell debris. The supernatants were further used for immunoprecipitation. Flag-, GFP-, or Myc-tagged proteins were immunoprecipitated using anti-Flag, anti-GFP, or anti-Myc pre-conjugated beads at 4°C overnight. The immunoprecipitates were washed three times with NETN lysis buffer and subjected to the assessment by western blotting.

For endogenous immunoprecipitation targeting endogenous RNaseH1 and TLK2, HEK293T cell lysates in NETN buffer were concentrated to 1mg for every immunoprecipitation condition. Cell lysates at 1mg were treated with or without benzonase nuclease (Sigma-Aldrich, Cat#E1014, 250 units) for 2h followed by incubation with either RNaseH1 or TLK2 antibodies (2µg of antibodies per 1mg of cell lysates) conjugated to Protein G beads (Thermo Fisher Scientific, Cat#10004D) at 4°C overnight. 1mg of cell lysates with conjugated antibodies to Protein G beads were washed three times with NETN lysis buffer and subjected to the assessment by western blotting. Non-conjugated Protein G beads were used as a negative control. S9.6 immunoprecipitation was done the same way as endogenous immunoprecipitation, where 8µg of mouse S9.6 antibodies were conjugated to Protein G beads. Then, 2mg of HEK293T lysates was incubated at 4°C overnight with 8µg of S9.6-Protein G beads conjugated complex. Mouse normal IgG2a antibodies conjugated to Protein G beads were used as a negative control. All antibodies for IP experiments are shown in **Supplementary Table S4**.

### Tandem affinity purification and mass spectrometry (TAP-MS)

Tandem affinity purification was performed as described^65^, using SFB-RNaseH1^WT^ and SFB-RNaseH1^S76A^ plasmids. Cells expressing SFB-RNaseH1 were lysed in NETN buffer (150mM NaCl, 0.5mM EDTA, 20mM Tris-Cl at pH 7.5, 0.5% NP-40) with protease inhibitors for 20 min at 4°C and then spun down at 10,000rpm for 30 min. The supernatant was collected as the soluble fraction. The pellet was then digested chromatin extraction buffer (1x NETN lysis buffer, 100mM MgCl and 5µL turbonuclease) for 1h, then spun down at 4°C. The supernatant was then collected as the chromatin fraction. Both fractions were incubated with streptavidin beads at 4°C overnight, washed and eluted with biotin (2mg/mL). The eluates were incubated with S beads at 4°C overnight. S beads were washed 3 times with NETN buffer and eluted by boiling in 1x Laemmli buffer. The immunoprecipitants were subjected to SDS-PAGE, stained with GelCode Blue Safe (Thermo Scientific, Cat#24594) and subsequently destained with water. Lanes for each sample were excised for mass spectrometry analysis. Peptides were analyzed using an Orbitrap Fusion mass spectrometer in data-dependent acquisition mode. Proteins were identified by database search using Mascot (Matrix Science).

### Western blotting/Immunoblotting

Cells were washed with 1x PBS, lysed in lysis buffer (100mM Tris at pH 6.8, 1% SDS), and boiled at 100°C for 10 min. Protein concentrations were quantified using a Pierce^TM^ BCA protein assay kit (Thermo Fisher Scientific, Cat#23227). Protein samples were mixed 1:6 with 6x SDS-PAGE loading buffer (100mM Tris at pH 6.8, 12% glycerol, 3.5% SDS, 0.2M DTT) and separated by polyacrylamide gels at 100V for 90 min. Proteins were transferred onto PVDF membranes at 250 mA for 90 min. Membranes were blocked in Tris-buffered saline containing 0.05% Tween-20 (TBS-T) and 5% skim milk at room temperature for 1h. Membranes were then incubated in primary antibodies at 4°C overnight. Membranes were washed three times with TBS-T and incubated in secondary antibodies conjugated to horseradish peroxidase (1:1000) at room temperature for 1h. Membranes were washed three times with TBS-T and then incubated with Clarity Western ECL Substrate (Bio-Rad, Cat#1705061). The signals were visualized using a ChemiDoc^TM^ Touch Imaging System (Bio-Rad) with ImageLab v6.0.1. software. All antibodies for Western blotting/Immunoblotting experiments are shown in **Supplementary Table S4**.

### Immunofluorescence

Cells were plated on coverslips and allowed to adhere for 16h. For S9.6 staining or the combination of S9.6 and GFP (or RNaseH1) staining, cells were fixed with ice-cold 100% methanol at –20°C for 20 min and permeabilized with 1x Phosphate-buffered saline (PBS) containing 0.1% Triton X-100 for 5 min on ice. Subsequently, cells were blocked in blocking buffer (1x PBS, 0.5% Triton X-100, 5% bovine serum albumin) for 1h at room temperature before primary antibody (1:1000) incubation overnight at 4°C. After washing three times with wash buffer (1x PBS, 0.1% Triton X-100), cells were incubated with respective secondary antibodies conjugated with fluorophores (1:1000) for 1h at room temperature. Cells were then stained with 4,6-diamidino-2-phenylindole (DAPI) for nuclei visualization and mounted using ProLong™ Gold Antifade Mountant (Thermo Fisher Scientific, Cat#P36930). Images were acquired on a Leica DMi8 Inverted Microscope (Leica Microsystems) and analyzed using Fiji/ImageJ software (National Institutes of Health).

For phospho-histone H2A.X staining, cells were fixed with 1x PBS containing 3% paraformaldehyde and 2% sucrose for 15 min on ice. Subsequently, cells were permeabilized with 1x PBS containing 0.5% Triton X-100 for 5 min on ice and blocked in blocking buffer (1x PBS, 3% BSA, 0.05% Tween-20, and 10% skim milk) for 1h at room temperature. Cells were incubated with primary antibody (1:1000), rabbit monoclonal anti-phospho-histone H2A.X (Ser139) (clone 20E3), overnight at 4°C and washed three times with wash buffer (1x PBS, 0.05% Tween-20). Cells were incubated with an anti-rabbit secondary antibody conjugated with a fluorophore (1:1000) for 1h at room temperature, stained with DAPI, and mounted using ProLong™ Gold Antifade Mountant. Images were acquired on a Leica DMi8 Inverted Microscope (Leica Microsystems) and analyzed using Fiji/ImageJ software. All antibodies for immunofluorescence experiments are shown in **Supplementary Table S4**.

### DNA-RNA immunoprecipitation and quantitative PCR (DRIP-qPCR)

DRIP was performed as previously described^53^. Briefly, DNA was extracted with phenol/chloroform in MaXtract High Density phase lock tubes (Qiagen, Cat#129056), precipitated with EtOH/sodium acetate, washed with 70% EtOH, and resuspended in TE. DNA was digested with HindIII-HF, BsrGI-HF, XbaI-HF, EcoRI-HF, and SspI-HF (New England Biolabs) at 37°C overnight. For RNaseH-treated samples, 4.4µg of DNA was treated with *E. coli* RNaseH (New England Biolabs, Cat#M0523) overnight at 37°C overnight. DNA was purified by phenol/chloroform and precipitated with EtOH/sodium acetate, followed by 70% EtOH washes. 4µg of precipitated DNA was bound with 10µg of S9.6 antibody in 1x binding buffer (10mM NaPO4 pH 7.0, 140mM NaCl, 0.05% Triton X-100) overnight at 4°C. Magnetic Protein G Dynabeads were added for an additional 1h. Antibody-DNA complex were immunoprecipitated and washed 3 times in 1x binding buffer, followed by 1h incubation in Elution Buffer (50mM Tris pH8.0, 10mM EDTA, 0.5% SDS, Proteinase K (Thermo Fisher Scientific, Cat#25530049)) at 55°C. DNA was precipitated by EtOH/sodium acetate. Quantitative PCR of immunoprecipitated DNA fragments and input DNA was performed on a Quantabio Q-qPCR Instrument using PerfeCTa SYBR Green FastMix (Quantabio, Cat#95072-012). The primer sequences for DRIP-qPCR are shown in **Supplementary Table S1**.

### Quantification and statistical analysis

Statistical significance of immunofluorescence and DRIP-qPCR was determined using one-way ANOVA in PRISM software (GraphPad Software). Statistically significant differences are labeled with *, **, ***, or **** asterisks if p<0.05, p<0.01, p<0.001, or p<0.0001, respectively. n.s. denotes non-significance.

## Acknowledgements

We thank Dr. Leung for plasmid reagents. V.C. was partially supported by the UMN Clinical and Translation Science Institute A-PREP program. Y.C. was supported by the Targets of Cancer Training Program (NIH T32CA009138). H.E.T. was supported by the Paul K. and Evalyn Elizabeth Cook Richter Memorial Fund. S.S. is supported by the ACS postdoctoral fellowship grant number PF-23-1145387-01-ET from the American Cancer Society. S.C.L. is supported by grants from the Edward P. Evans Foundation Discovery Research Grant, the American Society of Hematology Scholar Award and Bridge Grant, the Mark Foundation for Cancer Research Endeavor Award, and the National Cancer Institute (R01 CA292932). H.D.N. is supported by grants from the Masonic Cancer Center, Edward P. Evans Foundation Discovery Research Grant, the American Society of Hematology Scholar Award, the NIH’s National Center for Advancing Translational Sciences (grants KL2TR002492 and UL1TR002494), the National Heart, Lung, and Blood Institute (R01HL163011), and the 2022 AACR Career Development Award to Further Diversity, Equity, and Inclusion in Cancer Research, which is supported by Merck, grant number 22–20–68-NGUY. This research was funded in part through the NIH/NCI Cancer Center Support Grant P30 CA008748.

## Author contributions

V.C., W.C., and H.D.N. conceptualized, designed the study and drafted the manuscript. All authors contributed to perform experiments, data collection, and data curation. All authors read and approved of the final manuscript.

